# Morphogenomic description of *Zonothrix hydroi* (Galeb, 1878) (Nematoda: Thelastomatoidea: Pseudonymidae) from the lesser silver water beetle *Hydrochara caraboides* (Linnaeus, 1758) (Coleoptera: Hydrophilidae) in Sweden

**DOI:** 10.64898/2026.11.30.770289

**Authors:** Jans Morffe, Oleksandr Holovachov

## Abstract

Arthropod pinworms of the family Pseudonymidae (Nematoda: Thelastomatoidea) are a small group of five genera and 28 species, most of them inhabiting the gut of water scavenger beetles (Coleoptera: Hydrophilidae). In this publication, *Zonothrix hydroi* (Galeb, 1878) is recorded for the first time in the lesser silver water beetle *Hydrochara caraboides* (Linnaeus, 1758) from Sweden. Both sexes of the species are redescribed and new morphometrical data is provided. The nuclear and mitochondrial genomes are assembled using long-read sequencing, being the first ones for the genus *Zonothrix* and the family Pseudonymidae. The *Z. hydroi* nuclear genome assembly is 100.99 Mb long, consisting of 4801 contigs, has an N50 of 78 kb and includes 85.7% of the BUSCO *nematoda_odb12* genes. The mitochondrial genome is 18869 bases long, includes a complete set of protein coding, rRNA and tRNA genes, and a non-coding region 408 bases long. The length and gene order of the mitogenome of *Z. hydroi* resembles those of *Travassosinema.* Single copies of the 28S and 18S rDNA genes were mined from the nuclear assembly. In the phylogram for the 28S rDNA *Z. hydroi* was recovered in a monophyletic clade with other species of the family Pseudonymidae.

## Introduction

The nematodes of the family Pseudonymidae (Oxyuridomorpha: Thelastomatoidea) constitute a relatively small group of 28 species belonging to five genera. Most of the taxa are present in the Neo- and Paleotropics (South America, Indian sub-continent and Madagascar) but some species were also found in the Holartic (North America, Europe and Central Asia) (e.g. Todd 1942; Kloss 1958, 1959; Adamson and Van Waerebeke 1992; Shah and Rizvi 2004; Guzeeva and Spiridonov 2013). Excepting the Malagasian *Jarryella ataenii* Van Waerebeke & Remillet, 1973, described from *Ataenius* sp. (Scarabaeidae) and *Pseudonymus terrestris* Camino & Reboredo, 2001 found in mole crickets from Argentina the remaining species are specific of the hind gut of water scavenger beetles (Hydrophilidae) (Van Waerebeke and Remillet 1973; Camino and Reboredo 2001).

The genus *Zonothrix* Todd, 1942 was erected in order to accommodate *Z. tropisterna* Todd, 1942, a pinworm species found in *Tropisternus lateralis* from Nebraska, USA (Todd 1942). The genus is characterized by their females with a dilated first cephalic annule, slightly clavate procorpus, isthmus as a constriction between procorpus and basal bulb, vulva near the posterior third of body with a protruding anterior lip, genital tract didelphic, and conical tail. Males present a cylindrical procorpus, conical tail, a single spicule and seven pairs of copulatory papillae arranged as one pair pre-cloacal sub-ventral, one pair adanal sub-lateral, three pairs around the cloaca, of which one pair is pre-, one pair is ad- and one pair is post-cloacal, and two pairs on tail, of which one is sub-lateral and one sub-ventral (Adamson and Van Waerebeke 1992). This is the second most diverse genus of the family, with 11 nominal species (Adamson & Van Waerebeke 1992; Shah and Rizvi 2004).

Galeb (1878) described *Oxyuris hydroi* Galeb, 1878 from the host species *Hydrochara caraboides* from an unspecified locality in France. Besides the brief original description and scarcely detailed illustrations, several morphological features mentioned in the description, specifically the shape of the oesophagus, the dilated first cephalic annulus, the vulva with the prominent anterior lip, the didelphic genital tract and the presence of filaments in the eggs, made Todd (1942) transfer the species in the genus *Zonothrix*. Adamson and Van Waerebeke (1992) emphasized the necessity of redescribe *Z. hydroi*.

In this publication a population of *Z. hydroi* from its type host *H. caraboides* was found in Sweden, and was used for redescribe the species and for obtain the nuclear and mitochondrial genomes using long-read sequencing. This constitutes the first record of the species for Sweden.

## Material and methods

### Collection of the hosts

Individuals of the lesser silver water beetle *H. caraboides* were collected in a retention pond in Lidingö municipality, Stockholm, Sweden. They were collected with a dip net, sweeping through marginal vegetation, submerged aquatic plants, and bottom debris. The content of the net was scattered on a tray or cloth and examined for beetles. Specimens were kept alive in plastic containers with water from the pond during transport to the laboratory.

### Processing of the hosts and nematodes

Hosts were killed by decapitation and immediately dissected using longitudinal incisions in both abdominal pleural membranes. Intestines were withdrawn from the body and dissected in dishes with 0.9% NaCl physiological solution. Nematodes found were killed with hot 0.9% NaCl (70°C) and fixed in 4% phosphate buffered formalin for morphological studies. One juvenile specimen was washed in nuclease-free water, followed by 10 s in 0.1% Tween 20 plus two additional washes in nuclease-free water. It was cut in pieces, fixed in 4 µL of REPLI-g Advanced sc Storage Buffer (Qiagen, Maryland, US) and frozen at -20°C for molecular studies.

### Morphological and morphometric studies

For light microscopy the nematodes were transferred to anhydrous glycerin via the slow evaporation method (Seinhorst 1959) and mounted on permanent glass slides in glycerin with paraffin wax as support for the coverslips. The edges of the coverslips were sealed with nail polish. Nematodes were measured with the aid of a drawing tube attached to a Nikon Eclipse Ni microscope (Nikon, Tokyo, Japan). All curved structures were measured along the curved median line. De Man’s indices a, b, c and V% were calculated. Variables are shown as the range followed by the mean plus standard deviation in parentheses, the number of measurements is also given when it is different from the number of specimens. Micrographs were generated with a Sony ɑ6400 digital camera attached to a Nikon Eclipse 80i compound microscope (Nikon, Tokyo, Japan). Line drawings were made with the drawing tube. Scale bars of all figures are given in micrometers. In total, 2 females and 6 males were examined for morphology, accession numbers SMNH 234155–234160.

### Whole genome amplification and long read sequencing

Whole genome amplification was performed following the protocol of Lee *et al*. (2024). REPLI-g Advanced DNA Single Cell Kit (Qiagen, Maryland, US) was used for whole genome amplification, and T7 Endonuclease I (New England Biolabs, Massachusetts, US) was used for debranching of branched DNA. AMPure XP beads were used to clean-up both the amplified and debranched DNA. The concentration of DNA was assessed with the Qubit dsDNA HS Assay (Thermo Fisher Scientific, MA, USA) after each clean-up step. Sequencing library was prepared with the Rapid Sequencing Kit V14 – gDNA (Oxford Nanopore Technologies, Oxford, UK) following manufacturer’s instructions. Sequencing was performed using a MinION Mk1B device and MinION/GridION Flow Cell (DNA) FLO-MIN114. Raw nanopore signal data were basecalled with super accurate model using MinKNOW (Oxford Nanopore Technologies, Oxford, UK).

### Nuclear genome assembly

Draft genomes were assembled with *Flye* (Kolmogorov et al. 2019) and *Hifiasm* (Cheng et al. 2024) using usegalaxy.eu (The Galaxy Community 2026). Assembly mode (–nano-raw, –nano-corr, –nano-hq) and assembly type (regular or metagenomic) were varied in case of assembly with *Flye*. For *Hifiasm*, default presets were used. Quantitative completeness of draft assemblies was assessed using *BUSCO v.6.0.0* comparison against the *nematoda_odb12* reference dataset consisting of 596 universal single-copy orthologous genes (Tegenfeldt et al. 2025). *barrnap* (Galaxy version 1.2.2) on the usegalaxy.eu server (equivalent to standalone version 0.9, https://github.com/tseemann/barrnap) was used to mine both assemblies for Eukaryotic rRNA in order to confirm the identification of a target species, and to check for presence of contaminants, in particular for the host DNA. The draft assembly generated with *Flye* using “–nano-corr” mode and metagenomic assembly type was selected for further steps since it showed the highest *BUSCO* completeness. Completeness and contamination level of the draft assembly was further evaluated using *BlobToolKit* (Challis et al. 2020; https://www.sanger.ac.uk/tool/blobtoolkit/), and contigs identified as “chordata”, “arthropoda” as well as all non-metazoan contigs were removed. Purged assembly was again evaluated with *BUSCO v.6.0.0* by comparing it against the four most current reference datasets: *nematoda_odb12* (596 single copy-orthologs)*, nematoda_odb12.2* (1477 single-copy orthologs)*, chromadorea_odb12* (1126 single-copy orthologs) and *chromadorea_odb12.2* (2034 single-copy orthologs) (Tegenfeldt et al. 2025) and visualized using *BlobToolKit* (Challis et al. 2020). Annotation of protein coding genes was not performed due to absence of RNAseq data.

### Mitochondrial genome assembly

Nucleotide sequences of nematode mitochondrial genes were downloaded from the https://github.com/WormsEtAl/Nematode-Mitochondrial-Database (Gendron et al. 2023) and converted into a *BLAST*-compatible nucleotide mitochondrial reference database with the *usegalaxy.eu* installation of a *NCBI BLAST+ makeblastdb* (Altschul et al. 1990). Amino acid sequences of protein-coding genes were extracted from the mitochondrial genomes of 52 nematode species across the entire phylum downloaded from the NCBI GenBank, and converted into a *Diamond*-compatible amino-acid mitochondrial reference database with the *usegalaxy.eu* installation of *Diamond makedb* (Buchfink et al. 2021). *blastn* (Altschul et al. 1990) with E-value cutoff 0.001 was used to search the filtered raw reads against the nucleotide mitochondrial reference database, while *Diamond blastx* (Buchfink et al. 2021) set to invertebrate mitochondrial code and E-value cutoff 0.001 was used to search the filtered raw reads against the amino acid mitochondrial reference database. Notepad++ text editor was used to remove duplicate hits, and create a list of read sequence headers for the *seqkit* (Shen et al. 2024), which was used to pull relevant reads from the filtered raw reads file. Three input datasets, one based on *blastn* hits, one based on *diamond blastx* hits and one using combined hits were used as an input for the mitogenome assembly with *Canu* (Koren et al. 2017). Multiple assemblies were generated using the following constant settings: technology = Nanopore; maximum corrected overlap mismatch = 0.2; target coverage for corrected reads = 10; low coverage depth = 5; estimated genome size = 25k/50k. Four combinations of minimum read length / minimum overlap were used in parallel: 1000/500, 2000/1000, 3000/1500 and 4000/2000 for each estimated genome size, for a total of eight assemblies. *Mitos2* (Bernt et al. 2013) was used to extract COX1 from several randomly selected assemblies with the following settings: genetic code = Invertebrate (5), reference data = refseq63m, treat sequence as linear = false. This COX1 sequence was then identified using NCBI blastn against GenBank core nucleotide database (excluding uncultured and environmental sample sequences). Same COX1 sequence was used to positively identify remaining assembled contigs as belonging to the same target species, orient them in the same direction, align and circularize using *AliView* (Larsson 2014). Draft consensus assembly was created by combining all aligned contigs (circularized and partial) using majority rule approach. *minimap2* (Li 2021) was used to map raw reads against draft assemblies with the following settings: single or paired-end reads = single, select a profile of preset options = Oxford Nanopore read to reference mapping (map-ont). *pilon* (Walker et al. 2014) was used to improve draft consensus assembly based on *minimap2* output. *Mitos2* (Bernt et al. 2013) and *Aragorn* (Laslett et al. 2004) were used to annotate final mitochondrial genome assembly. Claude AI by Anthropic was used to identify repetitive regions and assembly artefacts in the final assembly. *samtools* (Danecek et al. 2021) was used to estimate the read coverage from the *minimap2* output while custom script (written by Claude AI by Anthropic) was used to normalize read depth values to get scores between 0-1. *Proksee* (Grant et al. 2023) was used to visualize the final assembly. A custom script (written by Claude AI by Anthropic on July 21^st^, 2026) was used to calculate the base composition and skewness of the mitogenome.

### Phylogenetic analysis

*barrnap* (Galaxy version 1.2.2) on the usegalaxy.eu server (equivalent to standalone version 0.9, https://github.com/tseemann/barrnap) was used to mine ribosomal RNA genes from the final assembly. Due to a paucity of 18S rDNA sequences for representative species of the Thelastomatoidea, the phylogenetic analyses were carried out using only the 28S rDNA marker. Several 28S rRNA sequences (partial fragments) were retrieved from GenBank and used in phylogenetic analysis. *Ascaris lumbricoides* (Ascarididae) was used as an outgroup. Multiple sequence alignment was made using MUSCLE (Edgar 2004) with the default parameters as implemented in MEGA12 (Kumar et al. 2024). MEGA12 was also used to identify the optimal model of evolution for the data set (GTR+G+I) following the corrected Akaike Information Criterion (AICc) and to construct a phylogenetic tree based on the Maximum Likelihood (ML) method. Nodal support was inferred by bootstrap analysis using 1,000 iterations.

## Results

*Systematics*

Family Pseudonymidae

*Zonothrix* Todd, 1942

*Zonothrix hydroi* (Galeb, 1878)

Figures 1–2, Table 1

### Female

Body C-shaped in heat-fixed specimens, notably robust, widening gradually posterior to the base of the first cephalic annulus, reaching its maximum width at the median region of body, then narrowing gradually towards anus (Fig. 1E). Cervical cuticle unarmed. Lateral alae absent. Head bearing eight paired, isomorphic, rounded papillae. Amphids lateral. First cephalic annulus conoid, truncate, slightly dilated (Fig. 1A), with rounded margins, *ca.* three corresponding head-lengths long and *ca.* 1.5 times its diameter. First cephalic annulus set-off from the head by a deep constriction (Fig. 1A). Cuticle annulated from the base of the first cephalic annulus to the level of the anus. Annuli more marked at level of the oesophagus. Stoma short, markedly sclerotized, similar in length to the head, its basal end surrounded by an oesophageal collar (Fig. 1A). Oesophagus consists of a muscular, sub-cylindrical corpus, the diameter near level of its base slightly larger than the diameter of its anterior region. Isthmus inconspicuous, as a constriction between the basal bulb and base of corpus. Basal bulb rounded, valve-plate well-developed. Intestine simple, sub-rectilinear, its fore region slightly dilated. Rectum comparatively short. Anus a crescent-like ventral slit, its concave side anteriorly directed. Nerve ring encircling corpus near the level of its base (Fig. 1B). Excretory pore ventral, located at *ca.* 1–1.5 corresponding body-widths posterior the basal bulb (Fig. 1B). Vulva a median transverse slit located at the beginning of the posterior third of body, its anterior lip hypertrophied forming a prominent vulval flap (Fig. 1E). Vagina muscular, directed anteriad. Genital tract didelphic-amphidelphic (Fig. 1E). Anterior ovary reflexed at level of the excretory pore. Distal end of the posterior ovary reaches or surpasses the level of the anus. Oocytes in single rows. Eggs numerous, ellipsoidal, smooth-shelled, surrounded by coiled filaments (Fig. 1D). Tail comparatively short, conical. Cuticle of the distal and median thirds of the tail thickened (Fig. 1C). Phasmids pore-like, lateral, located at *ca.* 60% of the tail length after level of the anus.

**Figure 1.**
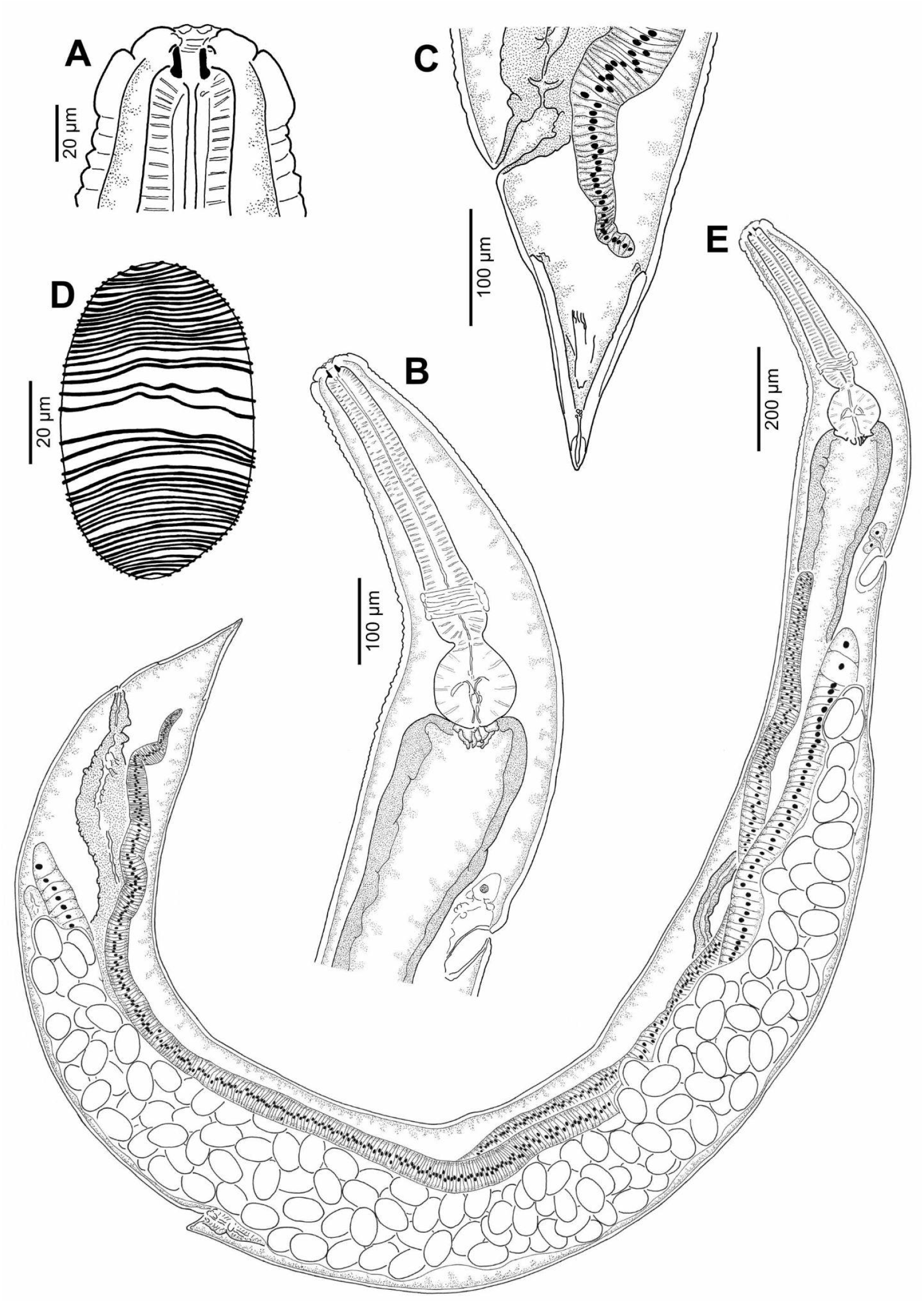
Line drawings of a female of *Zonothrix hydroi* (Galeb, 1878). A: Anterior body end showing first cephalic annulus and stoma; B: Anterior body end showing pharyngeal region and excretory pore (ventral side to the right); C: Posterior body end showing anus and tail (ventral side to the left); D: External view of the egg; E: Entire female (ventral side to the right).

### Male

Body smaller and more slender than that of females (Table 1), slightly robust and fusiform, widening from the anterior end with maximum width at ca. first third of the body, then narrowing towards cloaca (Figure 2E). Anterior end of body truncated, posterior end ventrally curved (Figure 2E). Lateral alae absent. Cephalic cap short, truncated, *ca.* 18 μm in diameter, 6 μm length. Cervical cuticle unarmed, presenting annuli from base of cephalic cap that extend towards posterior end of body, until the level of the last pairs of post-cloacal papillae, cuticle of the distal end of tail smooth. Annuli more marked at level of the oesophageal region. Amphids lateral. Buccal capsule very short, barely sclerotized. Oesophagus consisting of a muscular, sub-cylindrical corpus, slightly diminishing its diameter toward its base, which is well set-off from the short isthmus (Figure 1A). Basal bulb spherical, valve plate well-developed. Intestine simple, sub-rectilinear. Nerve ring encircles the corpus near its base, *ca*. 85% of its length (Figure 2A). Excretory pore ventral, located at *ca*. 1.5 corresponding body-widths posterior the basal bulb (Figure 2A). Monorchic. Testis ventral, distally reflexed, very short, starting at *ca*. four corresponding body-widths posterior the basal bulb (Figure 2E). Distal flexure of testis short, *ca*. one third corresponding body-width long. Spicule single, sclerotized, almost straight, capitulum rounded, slightly ventrally bent, proximal half of the shaft almost as wide as the capitulum, then its distal half tapers gradually toward a sharp tip, (Figure 2D). Fourteen copulatory papilliform sensilla present, four pre-cloacal and 10 post-cloacal (Figure 2B, C). First pre-cloacal pair sub-ventral, located at *ca*. 35 μm anterior to the level of cloaca. Second pair of pre-cloacal papillae ventral, close to the anterior lip of cloaca. First post-cloacal pair of papillae sub-ventral, ad-cloacal, followed by a ventral pair consisting of small papillae. One pair of large, mammiform post-cloacal papillae is located laterally at same level of the adcloacal pair. Last two pairs of post-cloacal minute papillae located close to each other at the beginning of a distal third of the tail, one pair ventral and the other sub-dorsal (Figure 2C). Tail comparatively short, conical, ventrally curved, ending in a sharp tip (Figure 2B, C).

**Figure 2.**
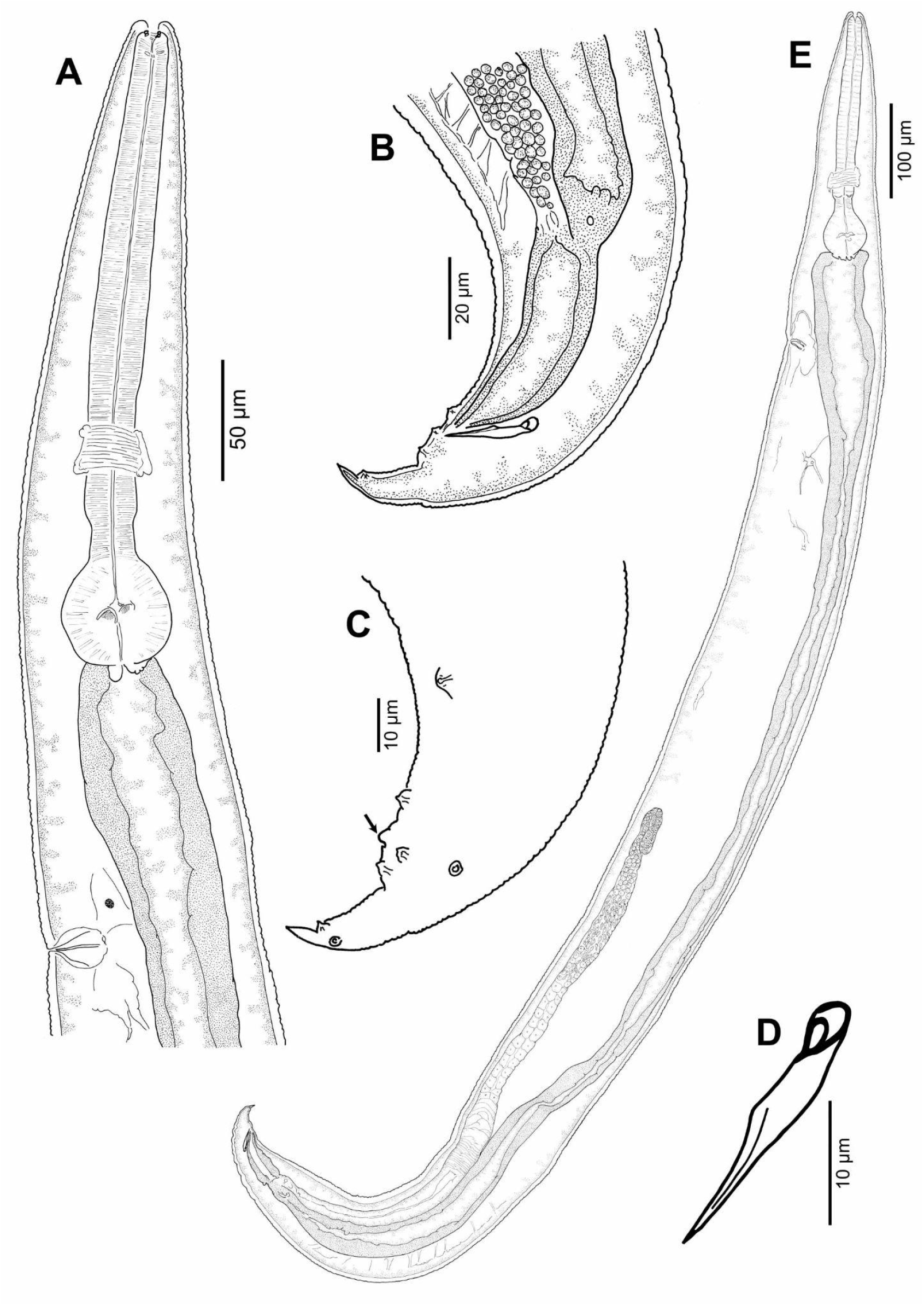
Line drawings of a male of *Zonothrix hydroi* (Galeb, 1878). A: Anterior body end showing pharyngeal region and excretory pore (ventral side to the left); B: Posterior body end showing cloaca, spicule, genital sensilla and tail (ventral side to the left); C: External view of the posterior body end showing cloaca (pointed by the arrow), genital sensilla and tail (ventral side to the left); D: Spicule (ventral to the left). E: Entire male (ventral side to the left).

**Table 1.** Morphometrics of *Zonothrix hydroi* (Galeb, 1878) from *Hydrochara caraboides* (Linaeus, 1758) from Lidingö Municipality, Stockholm, Sweden. All the measurements are given in micrometers unless otherwise indicated, in the form of the range followed by mean plus standard deviation in parentheses, the number of measurements is also given when different from the number of specimens.

| **Character** | Females (n = 2) | Males (n = 6) |
|---|---|---|
| a | 11.8–12.3<br>(12.1 ± 0.3) | 12.8–15.0<br>(13.9 ± 1.0) |
| b | 8.4–10.3<br>(9.4 ± 1.4) | 6.1–6.6<br>(6.3 ± 0.2) |
| c | 15.7–17.7<br>(16.7 ± 1.4) | 40.8–53.2<br>(46.2 ± 4.8) |
| V% | 68.0–68.8<br>(68.4 ± 0.6) | – |
| V’% | 93.6–94.4<br>(94.0 ± 0.5) | – |
| Total length (mm) | 3.870–4.602<br>(4.236 ± 0.518) | 1.441–1.761<br>(1.599 ± 0.150) |
| Maximum width | 327–374<br>(351 ± 33) | 97–133<br>(116 ± 15) |
| First cephalic annule<br>(length×width) | 19–28×77–88<br>(24 ± 6×83 ± 8) | – |
| Stoma length | 17 | 6–7<br>(7 ± 1) |
| Corpus length | 338–359<br>(349 ± 15) | 162–212<br>(188 ± 19) |
| Isthmus length | – | 14–21<br>(18 ± 3) |
| Basal bulb diameter | 100 | 36–48<br>(44 ± 5) |
| Oesophagus length | 445–462<br>(454 ± 12) | 222–278<br>(252 ± 22) |
| Nerve ring from anterior end | 304 | 155–193<br>(176 ± 14) |
| Excretory pore from anterior end | 707–711<br>(709 ± 3) | 229–402<br>(336 ± 61) |
| Vulva-anterior end (mm) | 2.662–3.128<br>(2.895 ± 0.330) | – |
| Tail length | 247–260<br>(254 ± 9) | 32–36<br>(35 ± 2) |
| Eggs | 76–85×48–55<br>(80 ± 3×52 ± 3, n = 5) | – |
| Spicule length | – | 25–28<br>(27 ± 1) |

### Host

*Hydrochara caraboides* (Linnaeus, 1758), Hydrophilidae, Coleoptera. Hindgut.

### Locality

Lidingö Municipality, Stockholm, Sweden.

### Nuclear genome assembly

The final decontaminated genome assembly has a total length of 100.99 Mb (Table 2), consisting of 4801 contiqs, with a N50 value of 78 kb and the longest contiq of 1.18 Mb. *BUSCO v.6.0.0* (Tegenfeldt et al., 2025) analysis using four latest reference datasets: *nematoda_odb12* (596 single copy-orthologs)*, nematoda_odb12.2* (1477 single-copy orthologs)*, chromadorea_odb12* (1126 single-copy orthologs) and *chromadorea_odb12.2* (2034 single-copy orthologs) identified 82.4-85.7% of the expected genes (Table 2), depending on the reference database used. The snail plot in Figure 3A. summarizes the scaffold length distribution for the final assembly, while the blob plot in Figure 3B shows the distribution of contigs by GC proportion and coverage.

**Figure 3.**
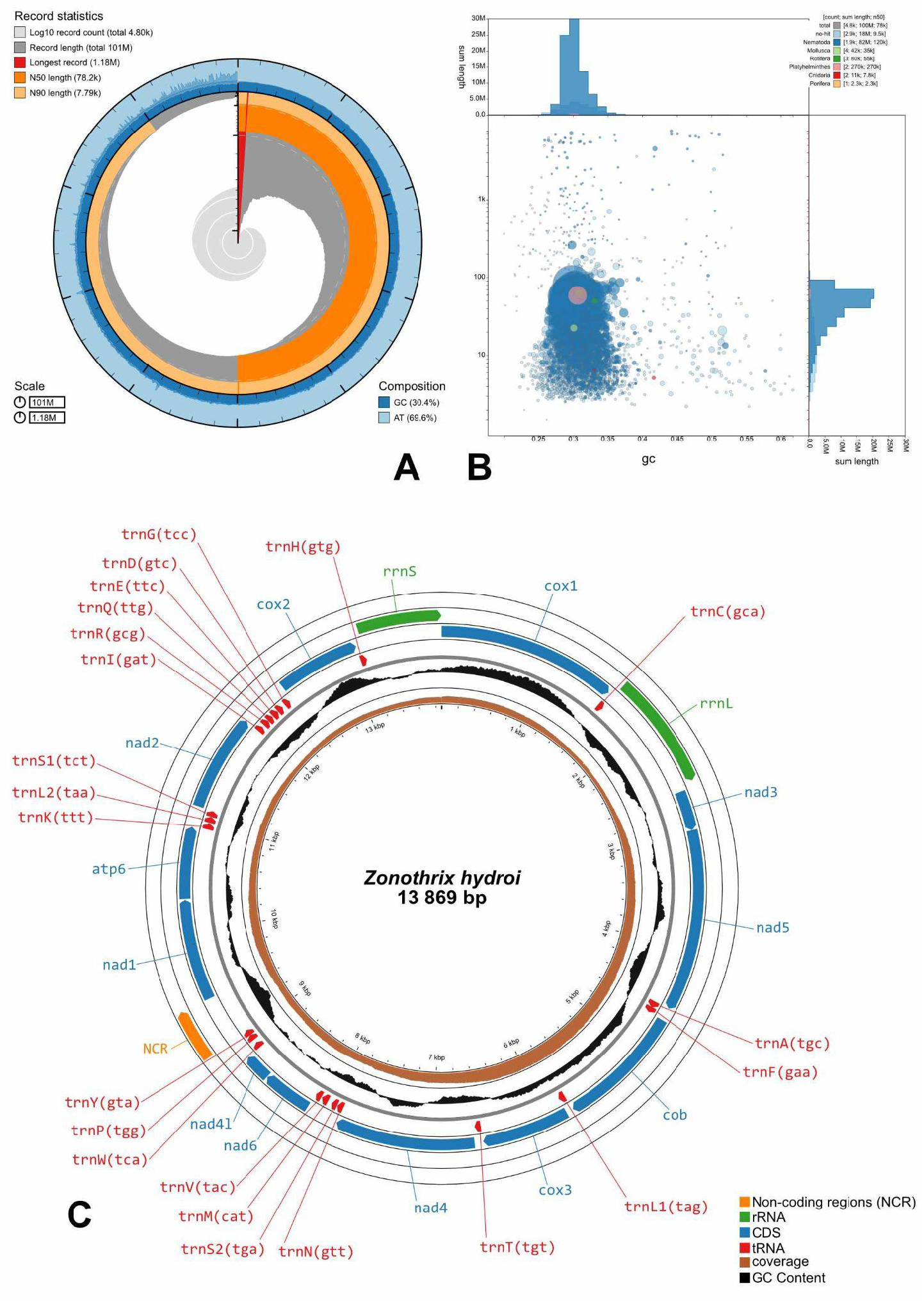
Nuclear (A-B) and mitochondrial (C) genomes of *Zonothrix hydroi* (Galeb, 1878). A: The BlobToolKit snail plot visualising the assembly metrics, the circumference represents the length of the whole genome sequence, the outermost blue tracks display the distribution of GC, AT, and N percentages, scaffolds are arranged clockwise from longest to shortest and are depicted in dark grey, the longest scaffold is indicated by the red arc, and the deeper orange and pale orange arcs represent the N50 and N90 lengths; B: The BlobToolKit blob plot visualising sequence coverage (vertical axis) and GC content (horizontal axis) with the circles representing scaffolds, with the size proportional to scaffold length and the colour representing phylum while the histograms along the axes display the total length of sequences distributed across different levels of coverage and GC content; C: Annotated mitogenome showing protein coding genes (blue), ribosomal RNA genes (green), transfer RNA genes (red), read coverage (brown), GC content (black) and repetitive region (yellow).

**Table 2.** Statistics of the nuclear genome of *Zonothrix hydroi* (Galeb, 1878) from *Hydrochara caraboides* (Linaeus, 1758) from Lidingö Municipality, Stockholm, Sweden.

| Accession | PRJEB129480 |  |  |  |
|---|---|---|---|---|
| Biosample |  |  |  |  |
| Assembly level | contiq |  |  |  |
| Span | 100.99 Mb |  |  |  |
| Number of contiqs | 4801 |  |  |  |
| Contiq N50 | 78 kb |  |  |  |
| BUSCO reference database (# of single copy orthologs) | nematoda odb12<br>(596) | nematoda odb12.2<br>(1477) | chromadorea odb12<br>(1126) | chromadorea odb12.2<br>(2034) |
| Complete (all) | 511 (85.7%) | 1229 (83.2%) | 945 (83.9%) | 1675 (82.4%) |
| Complete (single-copy) | 507 (85.1%) | 1215 (82.3%) | 933 (82.9%) | 1657 (81.5%) |
| Complete (duplicated) | 4 (0.7%) | 14 (0.9%) | 12 (1.1%) | 18 (0.9%) |
| Fragmented | 34 (5.7%) | 88 (6.0%) | 55 (4.9%) | 119 (5.9%) |
| Missing | 51 (8.6%) | 160 (10.8%) | 126 (11.2%) | 240 (11.8%) |

### Mitochondrial genome assembly

The complete mitochondrial genome has a total length of 13869 bp (Fig. 3C). Annotation using both *Mitos2* (Bernt et al. 2013) and *Aragorn* (Laslett et al. 2004) identified 36 genes (all encoded in the same direction), which consist of a complete set of 12 protein coding genes (PCGs) (*atp6*, *cob*, *cox1-3*, *nad1-6*, and *nad4L*), two rRNA genes (*rrnL* and *rrnS*) and 22 tRNA genes. The subunit 8 of the ATP synthase (*atp8*) is absent. Most of the PCGs (*atp6, cox1*, *cox3*, *nad1*, *nad2*, *nad4l*, *nad5* and *nad6*) use ATT as start codon, two PCGs (*cob* and *nad4*) use TTG and *cox2* and *nad3* use ATA. The most common stop codon was TAG, present in *cox1*, *cox2*, *nad1*, *nad3*, *nad6* and *nad4l*. Three PCGs (*atp6*, *cob* and *nad2*) end in the TAA codon, and three (*cox3*, *nad4* and *nad5*) use the incomplete “T” codon. One non-coding region (NCR) is present, between *trnY* and *nad1* (positions 9015-9422, 408 bp in length) (Table 3). The content of A-T is higher in this NCR (83.82%) (Table 4).

**Table 3.**
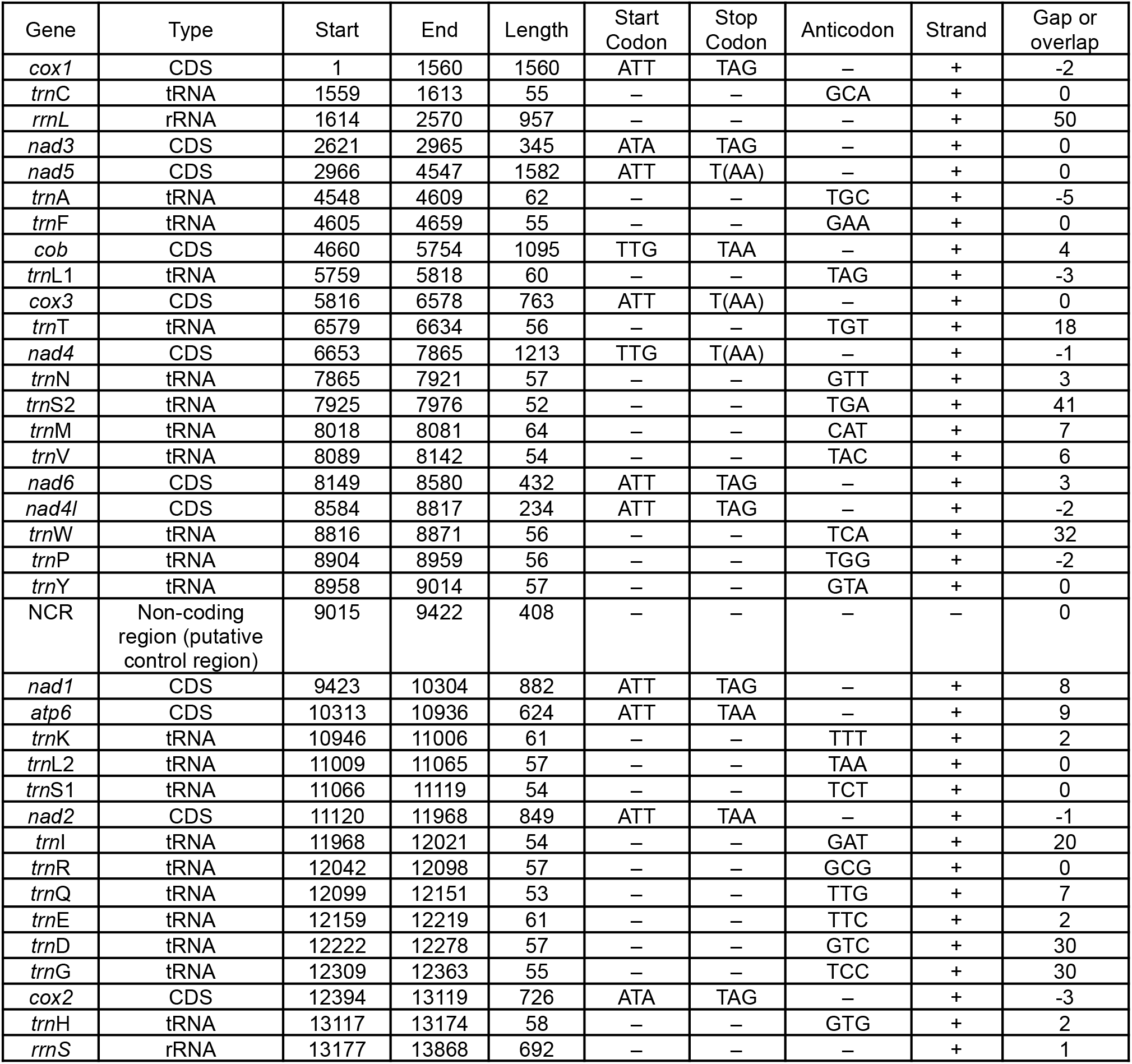
Annotations and gene organization of the mitochondrial genome of *Zonothrix hydroi* (Galeb, 1878). Positive number in the “Gap or overlap” column indicates the length of the intergenic sequence, and the negative number indicates the length (absolute number) that adjacent genes overlap (negative sign). The forward strand is marked as “+” and the reverse strand as “-”. Abbreviations: CDS, coding DNA sequence; tRNA, transfer RNA. T(AA), incomplete stop codon (a single T) completed to TAA by polyadenylation.

| Gene | Type | Start | End | Length | Start Codon | Stop Codon | Anticodon | Strand | Gap or overlap |
|---|---|---|---|---|---|---|---|---|---|
| *cox1* | CDS | 1 | 1560 | 1560 | ATT | TAG | – | + | -2 |
| *trn*C | tRNA | 1559 | 1613 | 55 | – | – | GCA | + | 0 |
| *rrnL* | rRNA | 1614 | 2570 | 957 | – | – | – | + | 50 |
| *nad3* | CDS | 2621 | 2965 | 345 | ATA | TAG | – | + | 0 |
| *nad5* | CDS | 2966 | 4547 | 1582 | ATT | T(AA) | – | + | 0 |
| *trn*A | tRNA | 4548 | 4609 | 62 | – | – | TGC | + | -5 |
| *trn*F | tRNA | 4605 | 4659 | 55 | – | – | GAA | + | 0 |
| *cob* | CDS | 4660 | 5754 | 1095 | TTG | TAA | – | + | 4 |
| *trn*L1 | tRNA | 5759 | 5818 | 60 | – | – | TAG | + | -3 |
| *cox3* | CDS | 5816 | 6578 | 763 | ATT | T(AA) | – | + | 0 |
| *trn*T | tRNA | 6579 | 6634 | 56 | – | – | TGT | + | 18 |
| *nad4* | CDS | 6653 | 7865 | 1213 | TTG | T(AA) | – | + | -1 |
| *trn*N | tRNA | 7865 | 7921 | 57 | – | – | GTT | + | 3 |
| *trn*S2 | tRNA | 7925 | 7976 | 52 | – | – | TGA | + | 41 |
| *trn*M | tRNA | 8018 | 8081 | 64 | – | – | CAT | + | 7 |
| *trn*V | tRNA | 8089 | 8142 | 54 | – | – | TAC | + | 6 |
| *nad6* | CDS | 8149 | 8580 | 432 | ATT | TAG | – | + | 3 |
| *nad4l* | CDS | 8584 | 8817 | 234 | ATT | TAG | – | + | -2 |
| *trn*W | tRNA | 8816 | 8871 | 56 | – | – | TCA | + | 32 |
| *trn*P | tRNA | 8904 | 8959 | 56 | – | – | TGG | + | -2 |
| *trn*Y | tRNA | 8958 | 9014 | 57 | – | – | GTA | + | 0 |
| NCR | Non-coding region (putative control region) | 9015 | 9422 | 408 | – | – | – | – | 0 |
| *nad1* | CDS | 9423 | 10304 | 882 | ATT | TAG | – | + | 8 |
| *atp6* | CDS | 10313 | 10936 | 624 | ATT | TAA | – | + | 9 |
| *trn*K | tRNA | 10946 | 11006 | 61 | – | – | TTT | + | 2 |
| *trn*L2 | tRNA | 11009 | 11065 | 57 | – | – | TAA | + | 0 |
| *trn*S1 | tRNA | 11066 | 11119 | 54 | – | – | TCT | + | 0 |
| *nad2* | CDS | 11120 | 11968 | 849 | ATT | TAA | – | + | -1 |
| *trn*I | tRNA | 11968 | 12021 | 54 | – | – | GAT | + | 20 |
| *trn*R | tRNA | 12042 | 12098 | 57 | – | – | GCG | + | 0 |
| *trn*Q | tRNA | 12099 | 12151 | 53 | – | – | TTG | + | 7 |
| *trn*E | tRNA | 12159 | 12219 | 61 | – | – | TTC | + | 2 |
| *trn*D | tRNA | 12222 | 12278 | 57 | – | – | GTC | + | 30 |
| *trn*G | tRNA | 12309 | 12363 | 55 | – | – | TCC | + | 30 |
| *cox2* | CDS | 12394 | 13119 | 726 | ATA | TAG | – | + | -3 |
| *trn*H | tRNA | 13117 | 13174 | 58 | – | – | GTG | + | 2 |
| *rrnS* | rRNA | 13177 | 13868 | 692 | – | – | – | + | 1 |

**Table 4.** Base composition and skewness of the mitochondrial genome of *Zonothrix hydroi* (Galeb, 1878). Codon-position values were calculated from complete codons only (the terminal T of the T(AA) stop codons was excluded).

| Region | bp | A% | T% | C% | G% | A+T% | AT-skew | GC-skew |
|---|---|---|---|---|---|---|---|---|
| Complete mitogenome | 13,869 | 22.83 | 48.15 | 7.11 | 21.91 | 70.98 | −0.36 | +0.51 |
| Coding DNA sequence (CDS) |  |  |  |  |  |  |  |  |
| CDSs (all 12 genes) | 10,305 | 19.90 | 49.52 | 7.46 | 23.11 | 69.42 | −0.43 | +0.51 |
| First codon position | 3,434 | 24.55 | 41.85 | 7.78 | 25.83 | 66.39 | −0.26 | +0.54 |
| Second codon position | 3,434 | 17.12 | 52.30 | 11.21 | 19.37 | 69.42 | −0.51 | +0.27 |
| Third codon position | 3,434 | 18.05 | 54.37 | 3.41 | 24.17 | 72.42 | −0.50 | +0.75 |
| tRNA |  |  |  |  |  |  |  |  |
| tRNAs (all 22 genes) | 1,251 | 31.65 | 43.25 | 6.55 | 18.55 | 74.90 | −0.15 | +0.48 |
| rRNA |  |  |  |  |  |  |  |  |
| rRNAs (both genes) | 1,649 | 29.41 | 45.24 | 6.55 | 18.80 | 74.65 | −0.21 | +0.48 |
| rrnL (1614–2570) | 957 | 28.21 | 48.69 | 5.64 | 17.45 | 76.91 | −0.27 | +0.51 |
| rrnS (13177–13868) | 692 | 31.07 | 40.46 | 7.80 | 20.66 | 71.53 | −0.13 | +0.45 |
| Non-coding region (NCR) |  |  |  |  |  |  |  |  |
| NCR (trnY–nad1) | 408 | 42.16 | 41.67 | 3.92 | 12.25 | 83.82 | +0.01 | +0.52 |

### Phylogeny

One sequence of 4204 bp (GenBank accession number QB376646) containing the 3’ end of the ITS1, the complete 5.8S and ITS2 and almost the complete 28S rDNA was mined with *barrnap.* The comparison with the 28S rDNA of *Z. columbianus* Adamson & Buck, 1990 from USA (Carreno 2018), the only available sequence of the genus resulted in 860 conserved homologous positions and 135 variable positions (in an alignment of 1034 bp), none of them parsimoniously informative. Moreover, a 1799 bp sequence of the 18S rDNA gene was recovered (QB364655).

In the phylogram *Z. hydroi* is a sister-group of *Pseudonymus islamabadi* (Basir, 1941). *Pseudonymus spirotheca* (Gyory, 1856) is the sister group of the clade formed by *Z. hydroi* and *P. islamabadi* and *Zonothrix columbianus* is located basally to the aforementioned taxa. All these pseudonymid species form a monophyletic clade with pinworms from mole crickets as sister-group. The species of the family Thelastomatidae, *Hammerschmidtiella* spp. and *Cranifera cranifera* (Chitwood, 1932) form a well-supported clade that constitutes the sister-group of a clade formed by *Travassosinema* spp.

## Discussion

The length of the body of females (3.870–4.602 mm *vs.* 3.000–4.000 mm) and males (1.441–1.761 *vs.* 1.500 mm) from the Swedish population is similar to the type population from France. This is the only morphometric variable that can be compared since Galeb (1878) did not include other measurements in the original description of *Z. hydroi*. However, Galeb (1878) mentioned several features of the females that are characteristic of the genus *Zonothrix* and are present in our specimens, namely the vulva with a prominent anterior lip, didelphic genital tract, eggs with filaments coiled around the shell, and short and conical tail.

In the line drawings the dilated first cephalic annulus, the corpus with the dilated base and the isthmus as a constriction between the corpus and basal bulb are depicted. In case of males the author only remarked the presence of “an extremely short caudal appendage” and that the arrangement of the copulatory papillae was similar to *Oxyuris blatticola* Galeb, 1878, considered a synonym of *Blatticola blattae* (Graeffe, 1860) nowadays. In this publication we provide a more complete redescription, showing an arrangement of copulatory papillae consisting of seven pairs of papillae (two pre-cloacal and five post-cloacal) that coincides with other species of the genus (Adamson and Buck 1990; Adamson and Van Waerebeke 1992). This pattern clearly differs from *B. blattae* which presents four pairs arranged as two pre-cloacal and two post-cloacal (Chitwood 1932).

The present found constitutes the first record of the species *Z. hydroi* and the family Pseudonymidae in Sweden. However, other species of water scavenger beetles known to harbor pseudonymids occur in Sweden, namely *Hydrobius fuscipes* (Linnaeus, 1758), host of *Pseudonymus hydrobi* (Galeb, 1878) as well as *Hydrophilus piceus* (Linnaeus, 1758) and *H. aterrimus* Eschscholtz, 1822, hosts of *Pseudonymus spirotheca* and *P. islamabadi* (Gyory 1856; Galeb 1878; Basir 1941; Adamson and Van Waerebeke 1992; Guzeeva and Spiridonov 2013). It is likely that other pseydonymid nematodes can be found in Sweden if the aforementioned species of hosts (or other) are surveyed.

The nuclear genome of *Z. hydroi* is the first published for the family Pseudonymidae and second for the superfamily Thelastomatoidea obtained using long-read sequencing data, in addition to *Cranifera cranifera* (Morffe et al. 2026a). There are only two additional nuclear genomes of arthropod pinworms: *Thelastoma shijiazhuangense* Zeng, Yuan, Liu & Meng, 2024 and *Travassosinema thyropygi* Hunt, 1996 (Lü et al. 2026), both based on Illumina short-read sequencing with no assembly or annotation files being publicly available. The length of the nuclear genome of *Z. hydroi* is shorter than *C. cranifera* (100.99 Mb *vs.* 242.73 Mb). The number of contiqs was lower in *Z. hydroi* (4801 *vs.* 7562) and the N50 was superior (78 kb *vs.* 43 kb). However, the *BUSCO v.6.0.0* (Tegenfeldt et al. 2025) identified a higher number of the expected genes in *C. cranifera* (86.7-90.9% *vs.* 82.4-85.7%).

So far, only four mitogenomes of arthropod pinworms are available, two belonging to the family Travassosinematidae: *Travassosinema giganteum* Xu, Zhang, Zhang & Li, 2026 and *T. sinense* Xu, Zhang, Zhang & Li, 2026 (Xu et al. 2026) and two belonging to family Thelastomatidae: *Cranifera cranifera* (Morffe et al. 2026) and one unidentified species of *Hammerschmidtiella* sp. The current study provides the first mitogenome of a species of the genus *Zonothrix* and of the family Pseudonymidae. The length of the mitogenome of *Z. hydroi* (13869 bp) is more similar to *T. sinense* (13842 bp) and *T. giganteum* (14145 bp) than to the thelastomatids *Hammerschmidtiella* sp. (24562 bp) and *C. cranifera* (24644 bp). The gene arrangement of *Z. hydroi* mitogenome also resembles those of both *Travassosinema* species, by the existence of several conserved gene blocks such as *cox1*/*tRNA*-Cys/*rrnL*/ *nad3*/*nad5*/ *tRNA*-Ala, *tRNA*-Phe/*cob*/*tRNA*-Leu1/*cox3*/*tRNA*-Thr/*nad4*, *nad6*/*nad4L*/ *tRNA*-Trp/ *tRNA*-Pro and *tRNA*-Tyr/*nad1*/*atp6*. The more evident difference is the translocation of the conserved gene block formed by *cob*/*tRNA*-Leu1/*cox3*/*tRNA*-Thr/*nad4*, located upstream in *Z. hydroi* (Fig. 4A) but also there are a few translocated tRNAs. On the other hand, the differences with *C. cranifera* and *Hammerschmidtiella* sp. are bigger since their mitogenomes present repetitive regions that are absent in *Z. hydroi* mitogenome. In *C. cranifera* that region spans 9729 bp (Morffe et al. 2026) and in *Hammerschmidtiella* sp. there are several copies of PCGs (*cox3*, *cob* and *nad3-5*).

**Figure 4.**
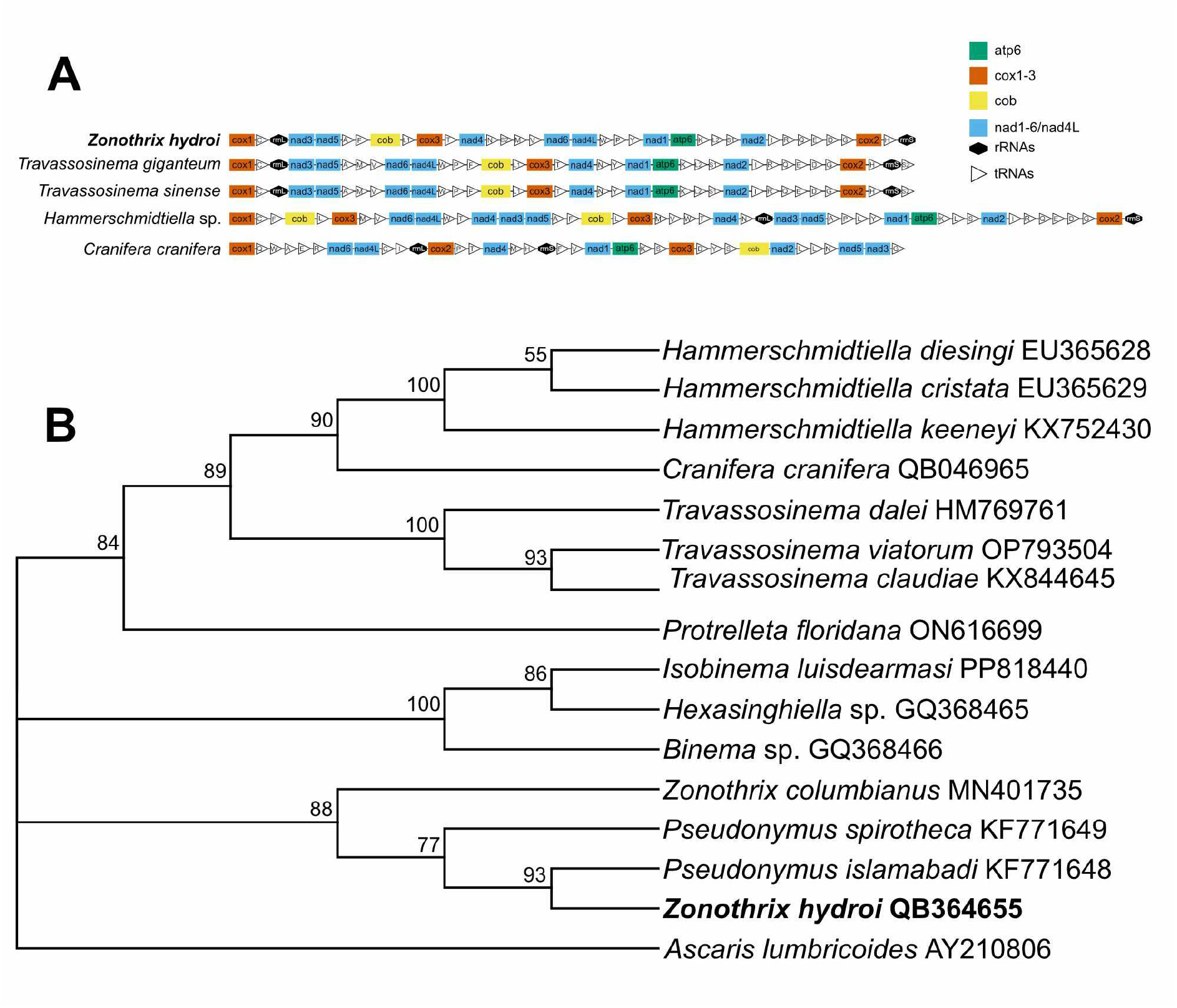
Gene arrangement of the available mitogenomes from parasitic pinworms from arthropods (A) and maximum likelihood (ML) tree inferred from the D2-D3 28S rDNA for several species of nematodes of the superfamily Thelastomatoidea with *Ascaris lumbricoides* (Ascarididae) as outgroup (B). Data from the present study is highlighted in bold.

Published and current phylogenetic analyses based on nuclear genes (Spiridonov and Guzeeva 2009; Morffe et al. 2022) are incongruent with the gene arrangement of the mitogenomes since they recovered the genus *Travassosinema* as closer to the family Thelastomatidae while *Zonothrix* and other pseudonymids are distant to them and appear to be more related to pinworms from mole crickets. According to Kern et al. (2020), to rely on gene arrangement solely to infer the phylogeny in Nematoda is not advisable since in some groups the gene order can be very variable, even in congeneric species. On the contrary, in other taxa the nearly identical gene arrangement makes impossible to infer their phylogeny.

The topology of the clade formed by the nematodes of the family Pseudonymidae in the 28S rDNA phylogram contradicts current classification: *Z. hydroi* is nested within the clade that includes also *P. islamabadi* and *P. spirotheca* while it is more distant from the congeneric *Z. columbianus* (Fig. 4B). Unfortunately, the amount of molecular data on the family Pseudonymidae is quite scarce, with four sequences of the 28S rDNA and three of the 18S rDNA, representing only four species and two genera. Many of the original descriptions are ancient, lack details and do not depict morphological features currently deemed crucial for proper identification and diagnosis of the taxa. Such limitations make it difficult to accurately infer the phylogeny of the family until more molecular and morphological information become available. Still, the current analysis shows that the family Pseudonymidae appear to be a monophyletic group, close to the pinworms from mole crickets as was previously reported by Morffe et al. (2022, 2026b). This topology is supported by several morphological characters, such as the presence of polar filaments in the eggs (a putative synapomorphy shared by travassosinematids from mole crickets and some pseudonymid genera) and males bearing more than four copulatory papillae.

## Data availability

Morphological vouchers on permanent glass slides are deposited in the invertebrate collection of the Department of Zoology, Swedish Museum of Natural History (SMNH), Stockholm, Sweden (accession numbers SMNH 234155–234160). Raw data and assembled nuclear genome assembly are available from the European Nucleotide Archive under the accession number [TBF]. Raw reads under BioSample number [TBF] and accession number [TBF] respectively. The curated nuclear genome is available under the accession number [TBF] and at https://www.ebi.ac.uk/ena/browser/view/[TBF]. The mitochondrial genome is available from the NCBI GenBank under the accession number [TBF]. The sequence with the partial ITS1, the complete 5.8S and ITS2 and partial 28S rDNA and the sequence of the 18S rDNA are available from the NCBI GenBank under the accession numbers QB376646 and QB364655, respectively.

## Author contribution

Jans Morffe performed collection and preservation of nematodes, DNA extraction, morphological analysis and generated genomic data; Oleksandr Holovachov conceptualized and supervised the study, collected the hosts and oversaw generation of genomic data. Both authors contributed to writing and approved the final version of the manuscript.

## Ethics approval and consent to participate

Not applicable. No ethics approval is necessary.

## References

Adamson ML and Buck A (1990) Pinworms from Water Scavenger Beetles (Coleoptera: Hydrophilidae) with a Description of a New Species, *Zonothrix columbianus* sp. n. (Oxyurida: Pseudonymidae), from Western Canada. Journal of the Helminthological Society of Washington 57 (1), 21–25.

Adamson ML and Van Waerebeke D (1992) Revision of the Thelastomatoidea, Oxyurida of invertebrate hosts 2. Travassosinematidae, Protrelioididae and Pseudonymidae. Systematic Parasitology, **21**, 169–188. 10.1007/BF00009698

Altschul SF, Gish W, Miller W, Myers EW and Lipman DJ (1990) Basic local alignment search tool. Journal of Molecular Biology 215, 403–410. 10.1016/S0022-2836(05)80360-2

Basir MA (1941) Two new nematodes from an aquatic beetle. Proceedings of the Indian Academy of Science 13, 163–167.

Bernt M, Donath A, Jühling F, Externbrink F, Florentz C, Fritzsch G, Pütz J, Middendorf M and Stadler PF (2013) MITOS: Improved de novo metazoan mitochondrial genome annotation. Molecular Phylogenetics and Evolution 69, 313–319. 10.1016/j.ympev.2012.08.023

Buchfink B, Reuter K and Drost HG (2021) Sensitive protein alignments at tree-of-life scale using DIAMOND. Nature Methods 18, 366–368. 10.1038/s41592-021-01101-x

Camino NB and Reboredo GR (2011) Dos nuevas especies de Nemátodos [Thelastomatidae] parásitas de *Neocurtilla claraziana* Saussure [Orthoptera, Gryllotalpidae] en Argentina. Bollettino del Museo civico di Storia naturale di Venezia 51, 31–37.

Carreno RA (2018) Pinworms (Nematoda: Thelastomatoidea) from Insects Collected in Mississippi, USA, with description of a new species of *Protrellus* Cobb, 1920 from the Cockroach *Ischnoptera deropeltiformis* Brunner von Wattenwyl, 1865 (Blattaria: Ectobiidae). Zootaxa 4531 **(4)**, 567–577. 10.11646/zootaxa.4531.4.7

Challis R, Richards E, Rajan J, Cochrane G and Blaxter M (2020) BlobToolKit – interactive quality assessment of genome assemblies. G3 Genes|Genomes|Genetics 10, 1361– 1374. 10.1534/g3.119.400908

Cheng H, Asri M, Lucas J, Koren S and Li H (2024) Scalable telomere-to-telomere assembly for diploid and polyploid genomes with double graph. Nature Methods 21, 967–970. 10.1038/s41592-024-02269-8

Chitwood BG (1932) A synopsys of the nematodes parasitic in insects of the family Blattidae. Zeitschrift für Parasitenkunde 5, 14–50.

Danecek P, Bonfield JK, Liddle J, Marshall J, Ohan V, Pollard MO, Whitwham A, Keane T, McCarthy SA, Davies RM and Li H (2021) Twelve years of SAMtools and BCFtools. GigaScience 10, giab008. 10.1093/gigascience/giab008

Edgar RC (2004) MUSCLE: multiple sequence alignment with high accuracy and high throughput. Nucleic Acids Research 32, 1792–1797. 10.1093/nar/gkh340

Galeb O (1878) Récherches sur les entozoaires des Insectes. Organisation et developpement des Oxyurides. Archives de Zoologie Experimentale et Générale 7, 283–389.

Gendron EM, Sevigny JL, Byiringiro I, Thomas WK, Powers TO and Porazinska DL (2023) Nematode mitochondrial metagenomics: a new tool for biodiversity analysis. Molecular Ecology Resources 23, 975–989. 10.1111/1755-0998.13761

Grant JR, Enns E, Marinier E, Mandal A, Herman EK, Chen C, Graham M, Van Domselaar G and Stothard P (2023) Proksee: in-depth characterization and visualization of bacterial genomes. Nucleic Acids Research 51(**W1**), W484–W492. 10.1093/nar/gkad326

Guzeeva EA and Spiridonov SE (2013) Molecular-taxonomic study of two species of *Pseudonymus* Diesing, 1857 (Oxyuridomorpha: Thelastomatoidea: Pseudonymidae) from water beetles (Coleoptera: Hydrophilidae) of Volga estuary. Russian Journal of Nematology **21 (2)**, 131–139.

Gyory A (1856) Uber *Oxyuris spirotheca* (nov. spec.). Sitzungsberichte der Kaiserlichen Akademie der Wissenschaften in Wien 21, 327–332.

Kern EMA, Kim T and Park JK (2020) The Mitochondrial Genome in Nematode Phylogenetics. Frontiers in Ecology and Evolution 8, 250. 10.3389/fevo.2020.00250

Kloss GR (1958) Nematódeos parasitos de Hydrophilidae (Col.). Atas de la Sociedade do Biologia do Rio de Janeiro 2, 21–23.

Kloss GR (1959) Nematódeos parasitando Hydrophilidae (Coleoptera) dos arredores de Belém (Estado do Pará, Brasil). Boletim do Museo Paraense Emilio Goeldi 21, 1–19.

Kolmogorov M, Yuan J, Lin Y and Pevzner PA (2019) Assembly of long, error-prone reads using repeat graphs. Nature Biotechnology 37, 540–546. 10.1038/ s41587-019-0072-8

Koren S, Walenz BP, Berlin K, Miller JR, Bergman NH and Phillippy AM (2017) Canu: scalable and accurate long-read assembly via adaptive k-mer weighting and repeat separation. Genome Research 27, 722–736. 10.1101/gr.215087.116

Kumar S, Stecher G, Suleski M, Sanderford M, Sharma S and Tamura K (2024) Molecular Evolutionary Genetics Analysis Version 12 for adaptive and green computing. Molecular Biology and Evolution 41, 1–9. 10.1093/molbev/msae263

Larsson A (2014) AliView: a fast and lightweight alignment viewer and editor for large datasets. Bioinformatics **30**, 3276–3278. 10.1093/bioinformatics/btu531

Laslett D and Canback B (2004) ARAGORN, a program to detect tRNA genes and tmRNA genes in nucleotide sequences. Nucleic Acids Research 32, 11–16. 10.1093/nar/gkh152

Lee YC, Ke HM and Tsai IJ (2024) Whole genome amplification and long read sequencing using ONT. protocols.io 10.17504/protocols.io.j8nlko5q5v5r/v2

Li H (2021) New strategies to improve minimap2 alignment accuracy. Bioinformatics 37, 4572–4574. 10.1093/bioinformatics/btab705

Lü L, Zhang SJ, Gu XH, Zhang D, Hugot JP, Gibson DI, Chen HX, Zhang Y, Xu HR and Li L (2026) Phylogenomics and the evolutionary history of the Oxyurida (pinworms). Cladistics 42: 610–621. 10.1111/cla.70047

Morffe J, García N, Véliz L, Hasegawa K and Carreno RA (2022) Morphological and molecular characterization of two species of nematodes (Oxyuridomorpha: Thelastomatoidea: Protrelloididae, Thelastomatidae) parasitic in the cockroach *Blaberus discoidalis* Serville (Blattaria: Blaberidae) from Cuba. Zootaxa 5194 (**1**), 092–108. 10.11646/zootaxa.5194.1.5

Morffe J, Guiglielmoni N, Wassey N, Gueddach K, Schuster A, Becker K, Bast J, Schiffer P and Holovachov O (2026a) Morphogenomic description of *Cranifera cranifera* (Chitwood, 1932) Kloss, 1960 from captive *Blaptica dubia* Serville, 1838 cockroach. Journal of Helminthology **100**, e151, 1–14. 10.1017/S0022149X26102569

Morffe J, García N and Hasegawa K (2026b) Morphological and molecular characterization of *Isobinema luisdearmasi* sp. nov. (Oxyuridomorpha: Thelastomatoidea: Travassosinematidae) from the mole cricket *Gryllotalpa orientalis* Burmeister, 1838 (Orthoptera: Gryllotalpidae) in Japan. Zootaxa 5821 **(1)**, 107–118. 10.11646/zootaxa.5821.1.7

Seinhorst JW (1959) A rapid method for the transfer of nematodes from fixative to anhydrous glycerin. Nematologica 4, 67–69. 10.1163/187529259X00381

Shah MM and Rizvi AN (2004) *Pseudonymus basiri* sp. n. and *Zonothrix alata* sp. n. (Pseudonymidae: Thelastomatoidea) from water beetle *Hydrophilus triangularis*. International Journal of Nematology 14, 229–235.

Shen W, Sipos B and Zhao L (2024) SeqKit2: a Swiss army knife for sequence and alignment processing. iMeta 3, e191. 10.1002/imt2.191

Spiridonov SE and Guzeeva EA (2009) Phylogeny of nematodes of the superfamily Thelastomatoidea (Oxyurida) inferred from LSU rDNA sequence. Russian Journal of Nematology 17 (**2**), 127–134.

Tegenfeldt F, Kuznetsov D, Manni M, Berkeley M, Zdobnov EM and Kriventseva EV (2025) OrthoDB and BUSCO update: annotation of orthologs with wider sampling of genomes. Nucleic Acids Research 53, D516–D522. 10.1093/nar/gkae987

The Galaxy Community (2026) The Galaxy platform for accessible, reproducible, and collaborative data analyses: 2024 update. Nucleic Acids Research 54, W105–W116. 10.1093/nar/gkag469

Todd AC (1942) A new parasitic nematode from a water scavenger beetle. Transactions of the American Microscopical Society, 61 (**3**), 286–289.

Van Waerebeke D and Remillet M (1973) Deux especes malgaches de Thelastomatidae (Nematoda) appartenant a un genre nouveau, *Jaryella tzimbazazae* gen. et sp. nov. et *Jarryella ataenii* sp. nov. *Cahiers ORSTOM, Serie Biologie*, 21, 239–250.

Walker BJ, Abeel T, Shea T, Priest M, Abouelliel A, Sakthikumar S, Cuomo CA, Zeng Q, Wortman J, Young SK and Earl AM (2014) Pilon: an integrated tool for comprehensive microbial variant detection and genome assembly improvement. PLoS ONE 9, e112963. 10.1371/journal.pone.0112963

Xu HR, Zhang Y, Zhang K and Li L (2026) Revision and molecular phylogeny of the genus *Travassosinema* (Nematoda: Oxyurida: Travassosinematidae) from millipedes in China, with broad reference to the Clade III nematodes. Zoological Journal of the Linnean Society 207(3), zlag105. 10.1093/zoolinnean/zlag105

